# Boolean Fingerprints of Human tRNA Synthetase Splicing Architectures Reveal Adaptive Ensembles of Variants

**DOI:** 10.64898/2026.12.13.771712

**Authors:** Haissi Cui, Zhiwen Xu, Yeeting E. Chong, Luke Burman, Leslie A. Nangle, Paul Schimmel

**Affiliations:** Department of Chemistry, University of Toronto, Toronto, ON M5S3H5, CA; aTyr Pharma, San Diego, CA 92121, USA; Department of Molecular Medicine, The Scripps Research Institute, La Jolla, CA 92037, USA

## Abstract

Our earlier work identified roughly 20 alternative splice isoforms for each of the 20 cytosolic aminoacyl-tRNA synthetases (ARSs) in human tissues and cells. Most resulting variants ablate or degrade the essential catalytic domains. Given their demonstrated cell signaling activities in animal and human subjects, we asked whether splice variants for the 20 ARSs are specific to each tissue and to each human subject, and whether they partner in specific ways. Using public RNAseq databases with entries validated in part by our earlier discovery of splice variants, and aware that a minute fraction of the ‘infinite number’ (20^20^) of possible splice variant combinations is used, we developed Boolean algebraic methods to display fingerprints for each ARS and its exon usage patterns. These Boolean fingerprints, aided by principal component analyses and dendrograms, revealed that splice variant ensembles were highly adaptive to specific tissues and showed wide variations according to the particular ARS. Further, Boolean fingerprint analysis proved useful as a discovery tool for the identification of biologically and uniquely expressed ARS exons. The results suggest a robust universe of ARS splice variants that are mostly utilized in ways which adapt to the individuality of each tissue and human. Our Boolean analysis here can be broadened to any protein family, allowing the exploration of exon usage patterns throughout tissues, developmental stages, and diseases.

## Introduction

Aminoacyl-tRNA synthetases (ARSs), through the aminoacylation of their cognate tRNAs, specify the genetic code in all species throughout the three kingdoms of life. This utilization of a single code (consisting of 64 codons) demonstrates that the highest level of complexity can be built out of a simple set of rules relating amino acids to specific mRNA codons. Humans encode 20 cytosolic ARSs, one for each of the canonical amino acids. ARS nomenclature follows the one-letter abbreviation of the amino acid followed by -ARS1, denoting the cytosolic form, for example, cytosolic arginyl-tRNA synthetase as RARS1. Two ARSs are fused together, yielding EPRS (glutamyl-prolyl-tRNA synthetase) and phenylalanyl-tRNA synthetase is formed as a dimer of dimers (FARSA/B).

On top of their canonical functions, ARSs add an additional layer of complexity to their biology through ARS splice variants (SVs). In human tissues and cells, we have previously identified more than 400 alternative splice sites, including nearly 300 exon-skipping events, for the 20 cytosolic enzymes (1) **(Table 1)**. The Ensembl database (2) includes over 1000 transcripts/SVs for the human ARSs with nearly 500 annotated as “Protein coding” (**Table 1**). Most of the SVs we discovered disrupted the catalytic site, redirecting the resulting proteins for activities outside of translation (1). Among the best studied are the generation of angiogenesis-regulating factors from YARS1 and WARS1 (3, 4), immune regulatory cytokine-like proteins from HARS1 and CARS1 (5, 6), and designated LARS1 isoforms to mediate cell signaling (7). Other functional isoforms are likely present. However, due to their comparatively low expression relative to wildtype and the tissue-specificity of their expression, they might yet await discovery.

**Table 1.** Cytosolic ARS SVs reported across Ensembl, GTEx, and a targeted deep-sequencing discovery study.

| **No** | **Gene name** | **Ensembl database<sup>a</sup>** |  |  | **GTEx database** |  |  |  | **aaRS SVs discovery study<sup>b</sup>** |  |
|  |  | **No. of transcripts/SVs** | **No. of transcripts annotated as "Protein coding"** | **Ensemble ID of WT/reference transcipt<sup>c</sup>** | **No. of transcripts/SVs<sup>d</sup>** | **No. of "Protein coding" transcripts<sup>e</sup>** | **Total exon No. of gene model** | **Exon No. of WT transcipt** | **No. of alternative splice sites<sup>f</sup>** | **No. of exon-skipping events<sup>f</sup>** |
|---|---|---|---|---|---|---|---|---|---|---|
| 1 | AARS1 | 80 | 33 | ENST00000261772.13 | 42 | 11 | 23 | 18 | 23 | 7 |
| 2 | CARS1 | 65 | 21 | ENST00000397111.9 | 15 | 4 | 25 | 21 | 11 | 8 |
| 3 | DARS1 | 33 | 18 | ENST00000264161.9 | 11 | 5 | 18 | 16 | 23 | 8 |
| 4 | EPRS1 | 28 | 15 | ENST00000366923.8 | 6 | 2 | 33 | 32 | 27 | 5 |
| 5 | FARSA | 20 | 14 | ENST00000314606.9 | 10 | 6 | 13 | 13 | 39 | 6 |
| 6 | FARSB | 46 | 17 | ENST00000281828.8 | 2 | 1 | 17 | 17 | 12 | 10 |
| 7 | GARS1 | 40 | 12 | ENST00000389266.8 | 33 | 8 | 23 | 15 | 18 | 3 |
| 8 | HARS1 | 49 | 24 | ENST00000504156.7 | 30 | 13 | 16 | 12 | 11 | 9 |
| 9 | IARS1 | 93 | 27 | ENST00000443024.7 | 42 | 7 | 36 | 33 | 10 | 3 |
| 10 | KARS1 | 29 | 17 | ENST00000302445.8 | 12 | 6 | 16 | 14 | 24 | 12 |
| 11 | LARS1 | 64 | 31 | ENST00000394434.7 | 32 | 10 | 37 | 32 | 35 | 10 |
| 12 | MARS1 | 86 | 27 | ENST00000262027.10 | 35 | 8 | 24 | 19 | 21 | 17 |
| 13 | NARS1 | 44 | 27 | ENST00000256854.10 | 12 | 5 | 14 | 14 | 12 | 4 |
| 14 | QARS1 | 75 | 31 | ENST00000306125.12 | 52 | 15 | 26 | 24 | 19 | 19 |
| 15 | RARS1 | 37 | 21 | ENST00000231572.8 | 10 | 2 | 17 | 15 | 16 | 3 |
| 16 | SARS1 | 46 | 27 | ENST00000234677.7 | 6 | 2 | 11 | 10 | 21 | 7 |
| 17 | TARS1 | 39 | 23 | ENST00000265112.8 | 16 | 7 | 25 | 19 | 58 | 5 |
| 18 | VARS1 | 37 | 19 | ENST00000375663.8 | 14 | 0 | 31 | 30 | 19 | 18 |
| 19 | WARS1 | 100 | 81 | ENST00000392882.7 | 44 | 32 | 21 | 11 | 12 | 8 |
| 20 | YARS1 | 46 | 17 | ENST00000373477.9 | 14 | 1 | 13 | 12 | 27 | 13 |
|  | **Total** | **1057** | **502** |  | **438** | **145** |  |  | **438** | **175** |

**<sup>a</sup>**Data derived from the Ensembl database (https://www.ensembl.org/, Genome Assemly: GRCh38.p14).
**<sup>b</sup>**Data derived from Supplementary Table 1 of our previous aaRS SVs discovery study (Lo et al., 2014, PMID: 25035493), in which six human RNA samples (human fetal and adult brain, primary human leukocytes, and cultured leukocyte cell types Raji B cells, Jurkat T cells, and THP1 monocytes) were enriched for the tRNA syntehtase transcriptome and deep sequenced for the identification of alternative splicing and exon-skipping events in ARS genes.
**<sup>c</sup>**WT: wildtype, which indicates cannonical reference transcript that encodes the wildtype full length ARS protein.
**<sup>d</sup>**The transcripts/SVs in GTEx were annnotated using the Ensemble ID. Not all transcripts in the Ensemble database were shown in GTEx (438 out of 1057 SVs were included).
**<sup>f</sup>**"Protein coding" was based on Ensembl annotation.
**<sup>g</sup>**Alternative splice sites and exon-skipping events were annotated relative to the reference transcript that encodes the wideypte full-length protein of each aaRS.

Many ARS SVs retain novel non-catalytic domains that were added in a progressive and accretive way as the Tree of Life was developed. These domains are commonly associated with cell signaling activities which maintain and restore homeostasis. From our initial ARS SVs discovery study and by examining the genes of the 20 human ARSs in various databases (1, 2, 8), we noted that these genes contain between 10 and 40 exons, averaging approximately 20 (**Table 1**). This number is higher than the human genome-wide mean of 10-11 exons per gene (9, 10), which reflects the multi-domain architecture of complex enzymes like the ARS family, and allows for greater splicing diversity to support novel functions. With 20 exons, there are in principle 2^20^ -1 possible SVs. This number, however, does not equate to a corresponding number of proteins as new mRNAs originating from skipped exons may result in premature stop codons that mediate nonsense-mediated mRNA decay (8, 11, 12). Cell surveillance mechanisms and splicing regulators favor specific SVs for particular tissues and environments. By treating the SVs of the 20 ARSs as a collective, we can analyze the combinations of different ARS SVs as a fluctuating ensemble whose composition responds to environmental cues within the host, reflecting on their stage of development and disease.

This impossibly large number of hypothetical combinations raises the question of what specific SV combinations are selected to be expressed in cells and tissues, and which combinations are common and which are idiosyncratic to the tissue and subject. In a coordinated way, an ensemble of ARS SVs can orchestrate mechanisms to respond to stress and disease. With that in mind we were interested in exploring the wealth of ARS SVs but lacked a way to annotate the various SVs in a way that enabled further analysis. For that reason, we turned to Boolean algebra, which uses binary (0,1) numbers which we used as ‘off’-‘on’ switches to represent exon exclusion-inclusion, allowing us to profile tissue-specific variants and model them as interconnected circuits.

Using this system of binary numbers based on 0’s and 1’s to designate the absence or presence of an exon, we collapsed different ARS SVs detected in a tissue to a single decimal number for each specific combination of exons. By color-coding these numbers, we could visualize the combinations of ARS exon usage patterns found in tissues to map their common and idiosyncratic features across different tissues and subjects, connections in dendrograms, and positionings in principal component analyses. These visualizations displayed a clear pattern of robust adaptions of ensembles of patterns to tissues. Through this method, we identified an EPRS1 variant with an additional exon that is predominantly expressed in brain. While our report here centers around ARSs, this analysis strategy can be broadened to any protein family to explore exon usage patterns throughout tissues, developmental stages, and diseases.

## Results

### Displaying ARS Splice Variants by Boolean Operations

To find a convenient and accurate way to describe the exon usage of each ARS in human tissues, and which is reflective of the combinations of all SVs, we flattened the complexity of ARS SVs by focusing on exons that could be detected by RNAseq. We then calculated Boolean numbers for each exon usage pattern of a given ARS and converted them to their decimal equivalents. This Boolean system displays any numerical value as a data string of 0’s and 1’s. For our purposes, we denoted exons as included (1) or excluded (0) and thereby achieved a reduction of data. This is a natural adaptation of the fast and defined interconversion between Boolean and decimal numbers used to store information in computing.

A simple example of a gene segment encoding just four exons separated by intervening sequences is shown in **Figure 1A**. Of the 15 possible exon combinations, just two are shown with their associated decimal equivalents. Decimal equivalents could be assigned to the other exon combinations as well, and thereby each has its own unique identifier.

**Figure 1.**
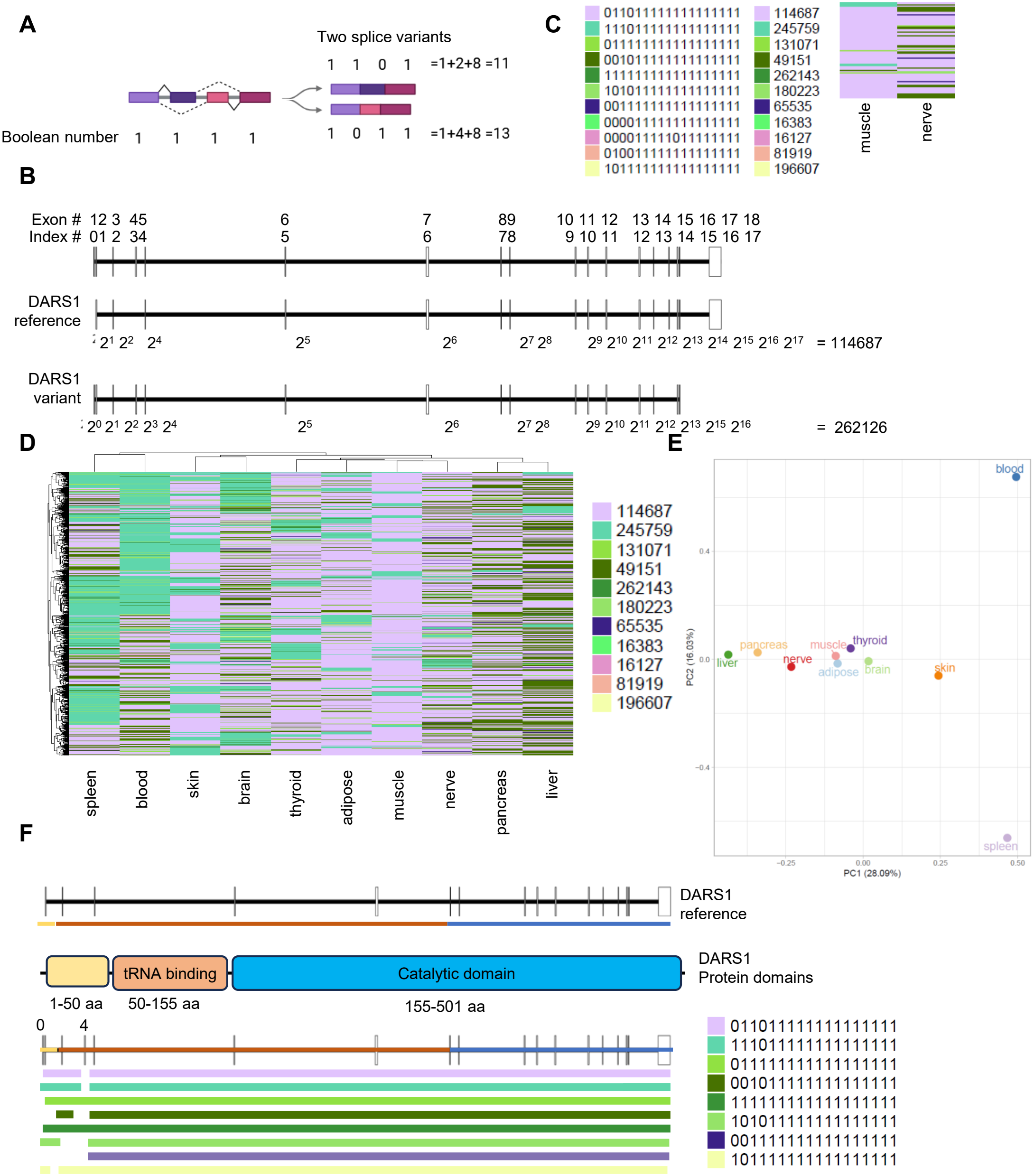
Reduction of *DARS1* splicing complexity using Boolean numbers. A) Scheme of Boolean number assignment and conversion to integers for two different exon combinations. B) Overview of Boolean number assignment and conversion to integers for *DARS1*. The *DARS1* reference sequence refers to the transcript encoding wildtype DARS1 protein. An example for *DARS1* variants identified by Lo et al. (1) is shown. C) Color coding to visualize exon usage patterns in individual human samples. A comparison between exon usage in muscle and nerve highlights the prevalence of exon usage in one over the other tissue. Each line depicts a tissue sample obtained from one individual human subject and each color represents a unique exon usage pattern. D) Hierarchical clustering (dendrogram) of *DARS1* exon usage patterns across different tissues. Note that the exon usage pattern of a number of SVs are collapsed into one number, allowing for the facile assessment of many datasets in a color-coded matrix. E) Principal component analysis (PCA) highlights the divergence of *DARS1* exon usage between tissues. F) Mapping of exons to DARS1 protein domains highlights the prevalence of exons.

To test this strategy, we explored the GTEx database (13), which provides a large dataset of human tissue samples, which were processed using a consistent computational pipeline. While the sheer scope of the GTEx database is enormous, comprising sequencing information from 54 tissues isolated from over 1000 individuals, samples were at times sequenced to a comparatively low read depth.

We therefore chose to focus on exon usage as opposed to exon-exon junctions as exon usage is generally more robustly detected for lowly expressed exons and therefore allows for higher sensitivity than exon junctions. Exons are also less biased by read length, making this approach compatible with most publicly available next generation sequencing sets. Of note, information on splice junctions is not included in this analysis as they are less likely to be captured in sequencing data sets with shorter read length and comparatively lesser depth.

To reduce noise, in all our analyses we applied a filtering step to exclude data sets which were misrepresenting exon usage by containing an unusually high or low read depth. Our considerations were that data with low coverage would be subject to the identification of exon usage patterns that suggest skipped exons, while data with disproportionally high coverage might report on exon inclusions that are not representative. To this end, we ranked all data sets by the first constitutive exon and then discarded sets that ranked between 0 and 0.25 as well as 0.75 and 1. These values were chosen to exclude data with fewer reads, which may be due to lower RNA quality, and to avoid the inclusion of exons found in less representative samples with high read counts. Overall, exon usage distribution was comparable to unfiltered data (**Supplementary Figure S1**), suggesting that data quality control would avoid reporting on extremes without overly truncating or misinterpreting the usable information. 393 instead of 818 samples were retained after filtering. Dendrogram shape was comparable between both, and all exon usage variants were preserved.

Of note, SV assignment in the GTEx database could be validated with any of our previous identification of SVs in different human cell types. In that analysis, we found the GTEx database includes transcript expression data for two fifths (438 out of 1057) of ARS SVs annotated in the Ensembl database (**Table T1**). Among these SVs, ∼40 overlap with those discovered in our previous study (1). Although the GTEx database did not explicitly annotate ARS SVs reported in Ensembl and/or our study, this would not affect our subsequent analysis of exon usage, which flattens an ensemble of SVs without dissecting individual SVs.

### Aspartyl-tRNA synthetase (DARS1) as an example for Boolean reduction of exon usage complexity

We trialed our approach with aspartyl-tRNA synthetase (DARS1), as fragments derived from DARS1 were recently identified as modulators of fibrosis (14). *DARS1* has 18 exons in the GTEx gene model of *DARS1* (**Figure 1B**). In the *DARS1* reference transcript sequence (Ensembl ID: ENST00000264161.9, encoding the wildtype DARS1 protein), exons #1 and #4 are skipped (**Figure 1B**). When assigning a Boolean number to the exon usage pattern of the *DARS1* reference sequence (011011111111111111), it therefore yields the number 114687 as an identifier (**Figure 1B**). In contrast, the exon usage of a previously annotated *DARS1* SV where only exon 15 is skipped, was assigned the identifier number 262126 following conversion from the Boolean number. We then applied this strategy in muscle and nerve sequencing data sets available on GTEx to map exon usage patterns in both tissues (exemplary data shown in **Figure 1C**). Numbers were assigned a unique color, allowing for facile visual identification of patterns. After probing samples for all deposited samples corresponding to individual human participants (over 1000 for blood), we found 11 exon usage patterns for *DARS1* across diverse tissues (**Figure 1C**). While muscle samples predominantly indicated the inclusion of exons in the reference transcript (114687, lavender), nerve showed a more diverse set of exon usage patterns as visualized by mixed numbers and colors (**Figure 1C**), with each line representing an individual. By expanding this system to over 20,000 publicly available data sets from different individuals, we were able to evaluate the spread of exon usage patterns across tissues.

We expanded our analysis across 10 different tissues of varying cell type complexity, developmental origin, and regenerative capacity (**Figure 1D**). The visualization as a colored assembly of lines summarizes our findings with about 1,000 individuals for highly sampled tissues, such as blood, but was down-sampled to match the tissue with the least number of individuals. Visual inspection alone suggested that a different exon usage pattern was common in blood and spleen samples, where the *DARS1* form 245759, corresponding to the inclusion of all exons except exon 4, was more common. (It is possibly significant that spleen and blood have similar origins in development.) While skin, brain and thyroid show many subjects with the same variant, they along with thyroid, pancreas and muscle show much more prevalence of the *DARS1* reference sequence 114687. By way of contrast, aside from blood and spleen, nerve, pancreas, and especially liver, are the most distinct in their exon usage patterns. Thus, the SVs composed of these exons adapted to both the individual subject and the specific tissue they originated from.

We could then further reduce complexity of this information by applying principal component analysis (PCA) to highlight tissues with exon usage patterns that diverged from the rest (**Figure 1E**). Blood and spleen were identified as clear outliers compared to other tissues, confirming the alignment of visual inspection with dimensionality reduction.

When back-calculating Boolean numbers to exon changes in defined protein domains, it becomes obvious that most included exons fell into the N-terminal domain of DARS1 and the tRNA binding domain (**Figure 1F**). The catalytic domain was predominantly found intact. However, it is important to note that SVs where exons are skipped relative to the highly expressed canonical reference sequence will likely not be represented in this data reduction method, as the skipped exon is present in the canonical sequence. This would lead to detection of any skipped exon from the canonical variant, leading to the assignment of 1 in the data reduced nomenclature. High expression levels of the ‘canonical’ ARS sequence would mask any reductions in exon usage and the binary readout that we are employing here would prevent their annotation.

### Simultaneous assessment of SVs exon usage patterns across all ARSs

We next expanded our Boolean number-based data reduction strategy to monitoring differences in all ARSs and for the assessment of their SVs exon usages. To highlight exon usage patterns that differ from the reference sequence, we colored the reference sequence uniformly black across all ARSs (**Figure 2A**). Strikingly, the variety of observed exons across muscle differed significantly between ARSs: while *WARS1* and *GARS1* featured among the most variants, illustrated by different colored stripes, others, such as *NARS1* did not display any exon usage variants (**Figure 2A**). Some ARS on the other hand showed only one exon usage pattern.

**Figure 2.**
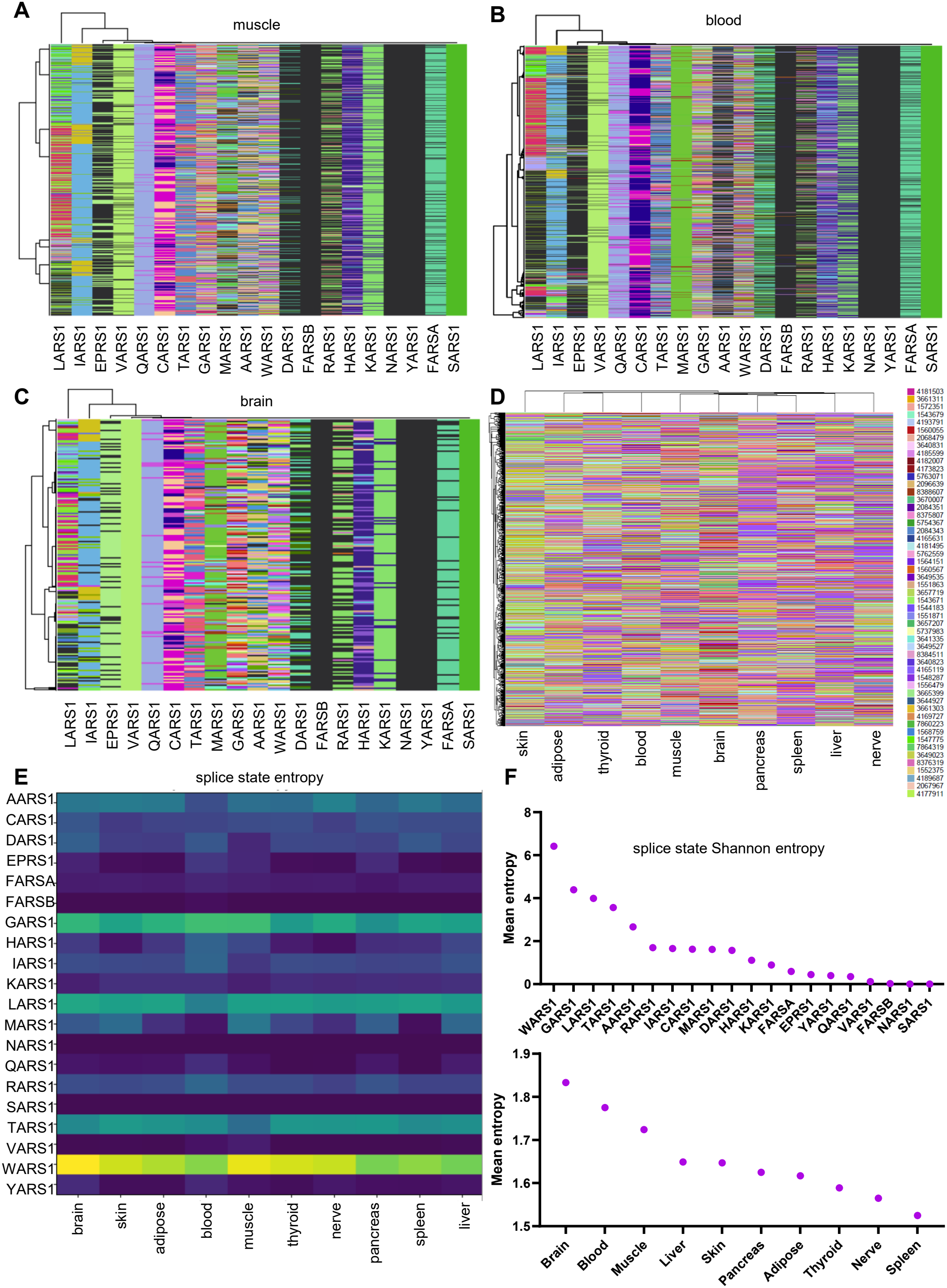
Comparison of ARS exon usage patterns across tissues. Hierarchical clustering (dendrogram) of exon usage patterns of 20 ARS genes in muscle (A), blood (B), and brain (C). (A-C) Reference sequences are colored black, exon usage variants are in distinct colors, each line represents one human subject. ARS genes with only one color indicate uniform exon usage across all samples. D) Exon usage pattern of *GARS1*, one of the ARSs with the most diversity in exon usage patterns. Only a partial legend is shown. E) Splice state Shannon entropy calculation – heatmap of assigned values. Differences in the variation between tissues and ARSs are visualized by colors. F) Calculated mean Shannon entropy scores for ARSs (upper panel) and tissues (lower panel) highlights the diversity differences between ARSs and the prevalence of alternative exon usage patterns in brain and blood.

When comparing to samples from blood (**Figure 2B**), differences in exon usages are easily visible: both frequency distributions of individual variants but also the number of detected variants are altered, suggesting that blood and muscle differ in ARS expression patterns. Interestingly, *AARS1* is predominantly found as non-reference associated variants in muscle but also as the reference sequence in blood. For other ARSs, overarching features, such as whether individual ARS are higher or lower in their post-transcriptional diversity and the dominance of SVs vs wildtype seem to be overall similar. For example, *NARS1* and *SARS1* were only found as reference and non-reference variant, respectively, in all samples, while *GARS1* and *WARS1* again showed the highest diversity in expressed variants. We also compared exon usage patterns in the brain (**Figure 2C**), which is known to have specific splicing patterns (15, 16). Again, visual comparison alone was able to reveal distinct patterns, including the disappearance of the reference sequence in *VARS1,* likely due to the common expression of a variant. Thus, all samples contained at least some expression of SV(s), and a unique distribution of patterning.

Assessing ARS variant distribution in context of each other allowed us to identify further ARSs with special patterns. As mentioned above, *GARS1* had among the highest variety, which was confirmed when plotting variant usage across different tissues (**Figure 2D**). The diversity of exon usage variants across individual human tissue donors highlights the potential of *GARS1* SVs for regulatory processes and motivates future investigations.

For a more quantitative assessment of exon usage diversity, we calculated splice state Shannon entropy (**Figure 2E**), where higher entropy indicates greater information content. The resulting values inform on the complexity of exon usage patterns for each. By stratifying by ARSs and tissue, we can confirm that *WARS1*, *GARS1*, and *LARS1* display the highest variation of exon usage variety (**Figure 2F**). Further, mean entropy values confirm that brain and blood exhibit the highest diversity in exon usage forms across all ARS species (**Figure 2F**).

### Identification of an EPRS1 variant enriched in the brain

When exploring ARS patterns in different tissues, we noticed that brain samples contained comparatively high percentages of *EPRS1* variants, which were found at much lower ratios in other tissues. We therefore compared exon usage patterns for *EPRS1* across tissues and found that, indeed, brain showed the predominant expression of a variant while the reference sequence was predominantly found in all other tissues (**Figure 3A**). PCA confirmed the visual inspection, with brain (and blood) clustering distinctively from all other tissues (**Figure 3B**). When converting Boolean identifiers back to exons, we found that the differences were derived from the insertion of a singular short exon, with 21 nucleotides/7 amino acids in frame to the reference sequence (**Figure 3C**). Interestingly, synthesis of the resulting EPRS protein variant was confirmed by data cited in the Human Protein Atlas and its existence was confirmed on protein levels through large scale proteomics studies (22, 23). The exon that we identified here is included in EPRS1-206, a transcript variant that is predicted to also be C-terminally truncated.

**Figure 3.**
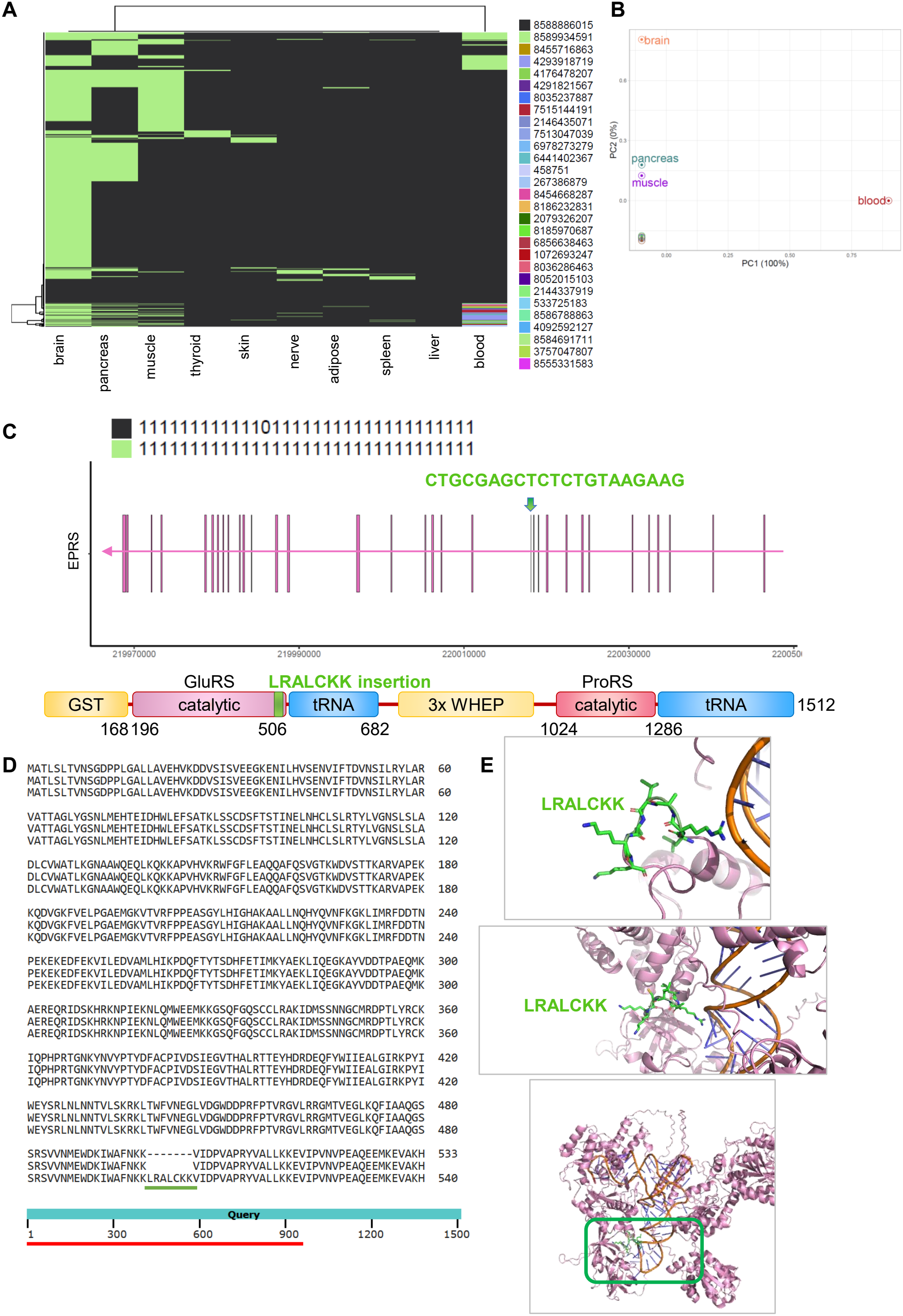
Identification of an *EPRS1* exon predominantly found in the brain. A) Hierarchical clustering (dendrogram) of *EPRS1* exon usage patterns across different tissues. Most tissues expressed predominantly the *EPRS1* reference sequence with blood being the only exception. The only common *EPRS1* variant was predominantly found in the brain with lesser presence in other tissues. B) PCA highlighting the unique exon distribution found in brain and blood. Note that other tissues show similar distribution and cluster on top of each other. C) Top: Overview of the EPRS1 gene, with exon 13 highlighted in green. The nucleotide sequence encoded by exon 13 is spelled out. Bottom: Domain architecture of the EPRS protein, with amino acid numbers referring to the reference sequence. The insertion site is highlighted in green and the amino acid sequence is spelled out. D) Top: Alignment of the resulting protein sequences comparing the reference wildtype EPRS1 protein and the variant including exon 13, showing the in-frame insertion of 7 amino acids. Bottom: Alignment scheme of reference EPRS1-201 (cyan, reference sequence) and EPRS-206 (red), which contains the 7 amino acid insertion peptide, and shows a C-terminal truncation of EPRS-206. E) Alphafold 3 modelling of EPRS1 with exon 13 included and tRNA. An additional 7 amino acids (green) are predicted to form a loop extending from a helix in the catalytic domain of EARS (glutamyl-tRNA synthetase) (upper panel). Alphafold modeling of EPRS-tRNA structure suggests that the side chain of the new helix may contact the anticodon stem of tRNA^Glu^.

Of note, EPRS is a fusion protein, in which EARS and PARS are joined but retain their ability to act as two enzymatically independent proteins (17). The insertion is situated near the active site of the catalytic domain of the EARS part of EPRS (**Figure 3D**). Alphafold 3 (18) modeling predicted the extension of an alpha helical domain (**Figure 3E**), with as yet unknown consequences for EPRS’ aminoacylation and its extensive non-canonical functions (19, 20). Overlay of the Alphafold model with PDB ID 1G59 (21), a structure of *Thermus thermophilus* EARS bound to tRNA, suggests that the insertion may interact with tRNA. Modeling of this EPRS variant with tRNA included in Alphafold suggested proximity to the anticodon stem of the tRNA, with residues predicted to pointing towards the nucleic acids.

### Identification of disease enrichment scores across two ARSs

Following the tissue-specific characterization of ARS variants, we explored whether variant usage could report on cell states. Due to limitations in the number of available samples, we first began by exploring the exon usage of ARS SVs in cultivated human fibroblasts vs skin samples (**Figure 4A**). Fibroblasts showed a clear distinction in their exon usage pattern compared to skin for *GARS1*, suggesting that the cultivation process for fibroblasts led to altered *GARS1* exon usage patterns. However, we noted the diversity in *GARS1* variants was higher in skin. Thus, our data reduction method appeared capture the transition from diverse cell type specific exon usage in complex tissues to a more restricted usage pattern in cell lines, and thereby informing on a constriction of alternative splicing events.

**Figure 4.**
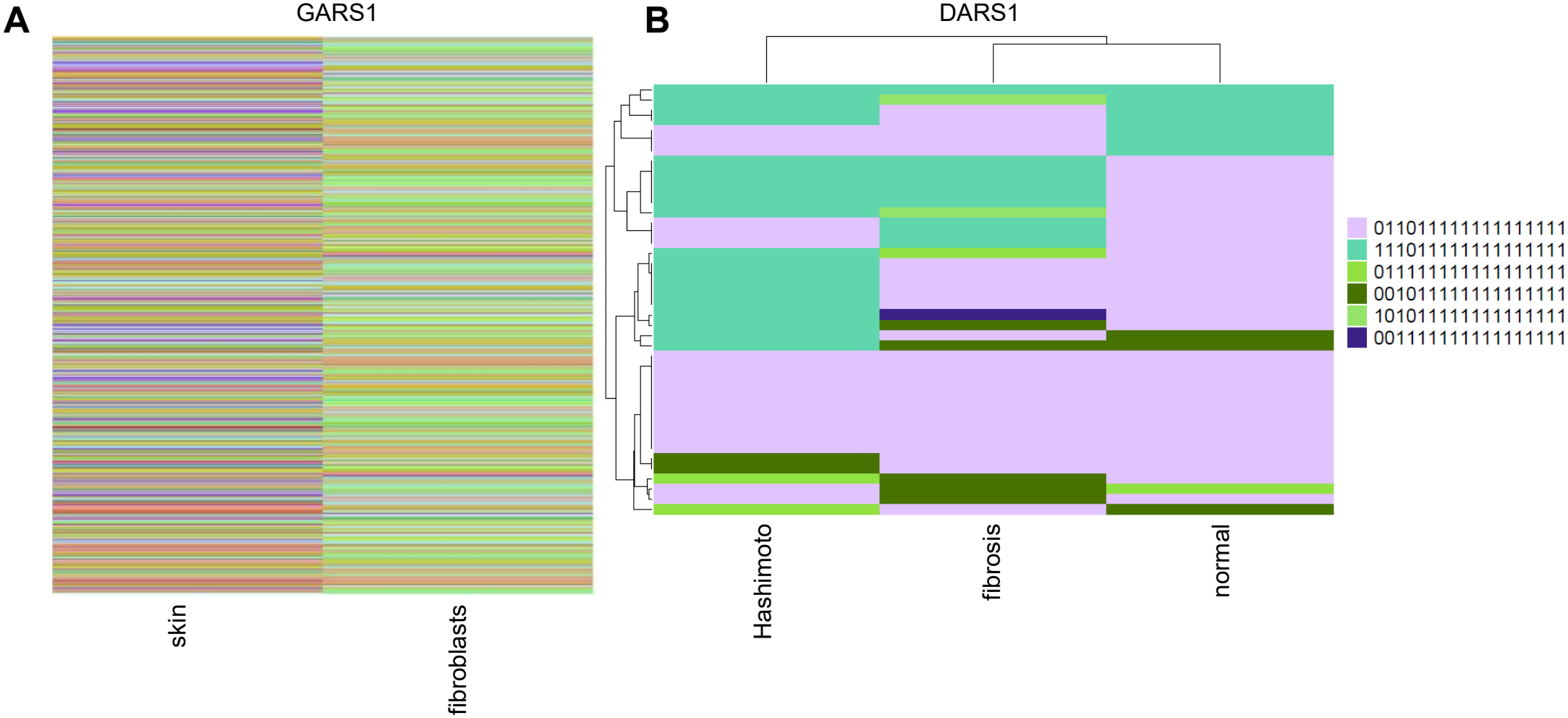
Exploration of exon usage patterns as indicators of cellular perturbation. A) *GARS1* exon usage changes upon cultivation of tissue. Comparison between skin and fibroblasts derived from skin biopsies suggest a reduction in exon usage diversity (n=379). B) Hierarchical clustering (dendrogram) of *DARS1* exon usage patterns in healthy and diseased states of thyroid tissue. A shift in the inclusion of *DARS1* exon 1 is visible in study participants diagnosed with Hashimoto’s thyroiditis, an autoimmune disorder (n=42). Chi-square test comparing Hashimoto and normal tissue: 934854, **** <0.0001, df 41, Chi-square test comparing fibrosis and normal tissue: 823355, **** <0.0001, df 41, Chi-square test comparing Hashimoto and fibrosis tissue: 913445, **** <0.0001, df 41.

We next explored disease vs healthy tissue. Due to the limitation of available data sets, we compared *DARS1* exon usage in thyroid tissue from healthy individuals vs samples obtained from patients with Hashimoto’s thyroiditis, an autoimmune disorder, causing fibrotic thyroids (**Figure 4B**). Clear differences were visible, with *DARS1* exon 1 predominantly included in samples from Hashimoto-affected tissues. This variant was also found in blood and spleen (**Figure 1D**). This distribution of exon 1 could reflect the increase in immune cell infiltration during Hashimoto’s thyroiditis (24). Regardless of the detailed explanation, these results confirm the suitability of the methods used here to identify systemic changes upon cell perturbations and may broadly inform on the identification of exons which are overrepresented or excluded in disease states.

## Discussion

We present here a method to reduce the complexity of exon usage information to allow facile analysis of large-scale datasets, the identification of tissue-specifically expressed exons, and comparison between tissues and exon usage patterns. By assigning Boolean numbers to exon usage patterns, we showed that complex exon usage information can be flattened for facile analysis, specifically to obtain tissue- and patient-specific information. This allowed us to assess exon usage patterns across ARSs in context with each other, identify ARSs with high and low variant usage, and tissue specific trends with regards to ARS expression complexity. Careful comparison highlighted a variant of *EPRS1*, which is predominantly found in the brain. This success further supports applications of our methods for identification of exons which are responsive to perturbation, for example, in disease.

Tissues with shared origin and composition were more similar in exon usage patterning: similarities between spleen and blood for example could reflect immune cell enrichment, because immune cells are produced in the spleen, as well as the high content of blood within spleen samples. Here, we took advantage of the richness unique to the GTEx dataset. While the number of disease-associated datasets were limited in the GTEx database, we foresee application of exon usage pattern mapping to other datasets which focus on comparisons between healthy and disease tissues.

The Boolean data compression we used does result in a loss of information: by reducing a complex splicing pattern to a single number, information on exon-exon junctions is lost. However, for our purposes, the most interesting and relevant questions centered on exon usage, because that generally imposes less restrictions on sequencing data acquisition methods and depth, allowing us to more robustly identify rarely used exons. This robustness is especially of importance when the dataset is grounded in human tissue, which cannot always be processed immediately and where RNA degradation can influence sequencing quality. It is also important to note that exons contained in the reference sequence will almost always be identified due to the high expression levels of ARS wildtype transcripts. This masking could lead to a biased representation of exon usage variation in different ARSs. For example, an ARS gene expressing SVs with additional exons will appear variable, whereas variability arising from exon skipping will be missed. Standard splicing metrics analyses, such as the Percent Spliced-In (ψ) score used by rMATS (25, 26) or SUPPA2 (27), provide high-resolution continuous variables for individual splicing events including exon-skipping events. However, this event-level detail generates high-dimensional datasets, making it difficult to perform macro-level evaluations. Nonetheless, by flattening this complexity into single identifiers, our Boolean approach offers a highly efficient, complementary approach to traditional analyses, enabling rapid sample-wide clustering to cleanly separate tissue-specific and disease-associated splicing architectures.

We identified an EPRS variant that is predominantly expressed in the brain (**Figure 3**). The 7 amino acid insertion maps to EPRS1-206 (28), which is predicted to be a C-terminally truncated version of EPRS, which only contains the EARS half and terminates within the WHEP domain (**Figure 3D**). Protein level evidence for this variant has been provided through large scale proteomics studies analyzed by Ezkurdia *et al*. (22).

As EARS tethers EPRS to the multi-tRNA synthetase complex (29, 30), incorporation of EPRS1-206 into the complex would lead to PARS missing from the multisynthetase complex, with so far unknown consequences. The fusion of EPRS from EARS and PARS occurred in single cell eukaryotic ancestors of animals and is conserved during metazoan evolution (31, 32), suggesting a tissue-specific relevance for splitting those two enzymes. This variant is further interesting in light of the extensive EPRS non-canonical functions that EPRS mediates as part of the GAIT complex (20, 32) and mTOR pathway (33). In addition to EPRS1-206, closer investigation of published EPRS variants supported several additional potential isoforms, including variants with a severely truncated N-terminus (13) and exon-skipping variants identified by Lo *et al.* (1).

Because of the diversity of biological functions which are mediated by a large ensemble of ARS SVs, we chose these variants for developing Boolean methods. Previous studies highlighted the role of ARS SVs as cytokine-like effectors of cell-cell communication (5, 6, 34, 35), the impact of ARS splicing on their localization (36, 37), as well as their cross-talk with splicing factors (38–40), which can in turn feed back to the regulation of ARS variant production. The Boolean formulations resulted in a major clarification of the dynamics of the shifting population of human SVs amongst individuals and in different environments. Due to the simple mathematical nature, this method could easily be transferred to other gene families, allowing the investigation of concerted splicing changes across tissues and during dynamic cell states, such as development and disease. By pairing the usage of Boolean numbers with state-of-the-art methods, such as nanopore-based sequencing of full-length mRNAs, the identification of new SVs could be guided to specific tissues and events. Approaches benefiting from both the sensitivity of exon usage-based methods and the definitiveness of sequencing whole transcripts would allow a better understanding of the complexity of ARS isoforms.

## Methods

### RNAseq data

All data were downloaded from the GTEx database (13). Exon usage data was extracted from deposited sequencing datasets with assignments following the use of flattened annotations, as documented by GTEx.

### Splice-state Shannon entropy

For each ARS gene within each tissue, we counted the number of samples exhibiting each distinct Boolean exon-usage pattern. Shannon entropy was calculated as \(H=-\sum_i p_i\log_2 p_i\), where \(p_i=n_i/N\), \(n_i\) is the number of samples with pattern \(i\), and \(N\) is the total number of samples analyzed for that gene and tissue. The sum was taken over observed patterns, and entropy was expressed in bits. Mean entropy for each gene was calculated across tissues, and mean entropy for each tissue was calculated across genes.

### Exon usage

All analysis and visualization was performed on RStudio, using R version 4.6.1 or previous versions. Nomenclature used here follows abbreviations used by GTEx. In brief, exon reads were downloaded from GTEx, and individual ARS were parsed out and saved separately. ARS reads were filtered by tissue as annotated in the SMTS column. The first constitutively included exon, referring to the first exon in the reference sequence, was determined manually and used to filter reads above the 25^th^ percentile and below the 75^th^. All exons with any detected reads were assigned 1 and exons without reads 0. Exon 0/1 flattened reads were concatenated into binary identifiers indicative of exon usage. Binary identifiers were converted to numbers either using base R or the package “compositions”. This was repeated for each of the 10 tissues investigated and for all 20 cytosolic ARSs. The “randomcoloR” package was used to assign colors, if explicitly mentioned, the reference sequence was set to black. Heatmaps were built using “ComplexHeatmap”. Autoplot, a function in “ggplot2”, was used for PCA plots. Scripts are available on https://github.com/Haissi/Boolean_Fingerprints.

## Acknowledgements

This research was enabled in part by support provided by Scinet, the Niagara and Trillium Cluster at the University of Toronto and the Digital Research Alliance of Canada (alliancecan.ca). HC acknowledges funding by the University of Toronto, the Canadian Institutes of Health Research (CIHR) PJT 497271, and by the Natural Sciences and Engineering Research Council of Canada RGPIN-2023-04305. PS funded this work from personal resources dedicated to research enterprises.

## Conflict of Interests

Z.X., E.C., L.B., and L.A.N. are employees of aTyr Pharma.

