## Supplementary Figure 1 for "Boolean Fingerprints of Human tRNA Synthetase Splicing Architectures Reveal Adaptive Ensembles of Variants"

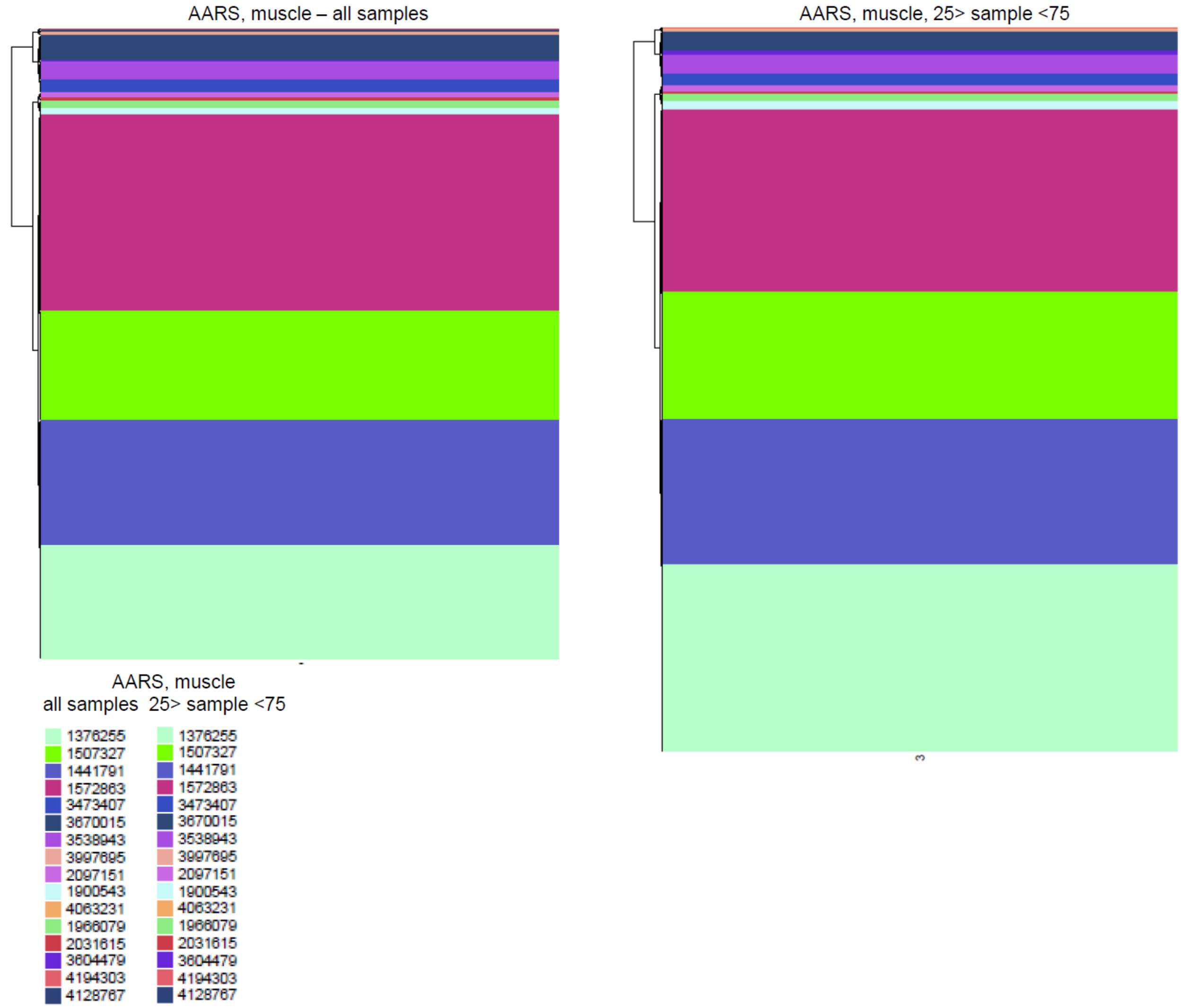


**Supplementary Figure 1.**

**Comparison between analysis of all samples vs samples with a threshold applied.** Samples with overly low and high read counts (lowest and highest 25%) for the first exon found in the reference sequence were excluded from the analysis. Comparison of data grouping through dendrograms suggests that patterns and exon usage variants are preserved.
